# Unexpressed genes predict copy-number burden in CRISPR dependency screens

**DOI:** 10.64898/2026.11.30.770230

**Authors:** Annewsh Dikshit, Arpita Dikshit

## Abstract

Dependency signatures are usually interpreted as gene function, but genes whose loss cannot affect a cell can also carry them, which held-out validation and cross-technology replication do not detect. This study presents a control-based calibration that measures how much of a dependency signature is expression-independent and how much overlaps with line-level genome state: whole-genome doubling (WGD), ploidy, aneuploidy and TP53/p53 status. It was applied to copy-number burden in DepMap 26Q3 (1,203 cell lines, 24 lineages). The signature generalized to unseen lineages (r = 0.392; null maximum 0.089) and was dominated by a p53-pathway axis, yet essentially unexpressed genes also predicted burden (r = 0.257; null maximum 0.110), versus 0.466 for matched expressed genes (index 0.55; 0.73 with dependency variance also matched). Genes never expressed in any line still carried it (n = 320; r = 0.174; null maximum 0.087). In CRISPR (879 lines), removing p53 activity, TP53 mutation, ploidy, WGD and the other added line-level covariates removed 65% of the unexpressed-gene signal and 54% of the matched-gene signal, whereas screen batch, library and screen days removed 3–4%. In RNA interference (354 lines), where no DNA is cut, removing ploidy, WGD, aneuploidy and p53 removed 85% and 63%. Applied to published gene lists, the calibration showed that WGD-selective and aneuploidy-selective associations lost 39–84% of their mean correlation after removal of the other genome-state variables, more than in matched random gene sets in 99–100% of resamples. Much of what appears as burden-selective, WGD-selective or aneuploidy-selective dependency is therefore shared with a common genome-state axis, including in genes that cannot act through function. Dependency signatures should be reported with an unexpressed-gene control and a genome-state decomposition.

## INTRODUCTION

Genome-scale CRISPR knockout screens performed in hundreds of cancer cell lines [20–24] with annotated models provide a way to build dependency maps in the same cells that are used to measure a genomic feature [25]. The common analysis learns the gene-weight signature of the feature, and reads the highly-weighted genes as biology. With the exception of three problems, that reading is safe. First, the Cas9 cutting at the amplified loci is toxic, and the resulting loss of fitness is gene independent, reflecting the copy number [26–28]. Chronos models this effect [39], but the extent to which there is any residual bias is unknown. Second, because lineages vary in both genome features and dependency [6,29], a signature that is learned on a pooled data set could be a signature of tissue of origin, but not a signature of the feature. Third, a signature carried by a gene that is not expressed by a cell cannot be required by a cell; such a gene can be used as a negative control. This concept is similar to control genes used to estimate unwanted variation in expression data [41], and unexpressed genes have been applied to count unwanted dependencies (false-positive ones) as well as to benchmark copy-number bias correction [43,44]. As far as we know they have not been used to calibrate a dependency signature.

Copy-number burden is used as a test case since there are strong biological expectations, and a known technical confounder, applies to this. One of the commonest hallmarks of cancer genomes is the occurrence of somatic copy-number alterations, with the proportion of the genome that is gained or lost differing by orders of magnitude between tumours [1–3]. Aneuploidy negatively affects proliferation [4,5], it is selected for in a tissue-specific fashion [6–8], and it affects protein homeostasis, cell-cycle control and drug response [9–11]. A high burden of chromosomal instability is also clinically relevant, with prognostic and therapeutic significance [12]; thus, a high chromosomal instability should leave a mark on the genes that are essential for tumour cells. Loss of p53 is the best-understood tolerance mechanism. Human cells that are aneuploid are arrested in a p53 dependent manner [13], the ATM–p53 pathway prevents aneuploidy from inducing tumorigenesis in mice [14], TP53 is one of the most commonly mutated genes across all cancer types [15,16] and whole genome doubling is strongly associated with TP53 status [17,18]. For the lines with the wild-type TP53, the dependence on MDM2, which tags TP53 [19] for degradation, is high and the same applies for MDM4 and PPM1D [16]. Thus, a dependency signature of burden is predicted to reveal p53 status. It remains to be seen what remains after p53 is taken out of the picture, whether the signature can be passed to tissues that it has never encountered, and how much of it might be due to the function of genes. Previous studies have associated aneuploidy with a variety of vulnerabilities such as genes involved in the mitotic checkpoint [30], genes involved in proteotoxic stress [31,32], genes involved in autophagic stress [31–34], a unique set of genetic vulnerabilities after whole genome doubling [35], and in isogenic aneuploid mammary cells, dependence on pyrimidine biosynthesis and oxidative phosphorylation genes [40]. These studies were not performed on held-out lineages with a null that repeats the entire procedure, nor tested against non-expressed genes, to our knowledge. In this study, we bring these elements together in a calibration for dependency signatures and apply it to 1,203 cell lines in 24 lineages, with each signature only tested within a lineage that was not used to learn (Fig. 1). There are five parts to the calibration: leave-one-lineage-out (LOLO) transfer with a permutation null that repeats weight learning; an unexpressed-gene negative control, summarized by an expression-independence index and refined by matching on copy-number features and dependency variance; a dose-response of transfer across expression bins; a test of the source of the expression-independent component, with a line-level baseline, and with RNA interference [42], where no DNA is cut; and a decomposition of the signal into the part shared with line-level genome state, which is also applied to published gene lists [30,35].

**Fig. 1.**
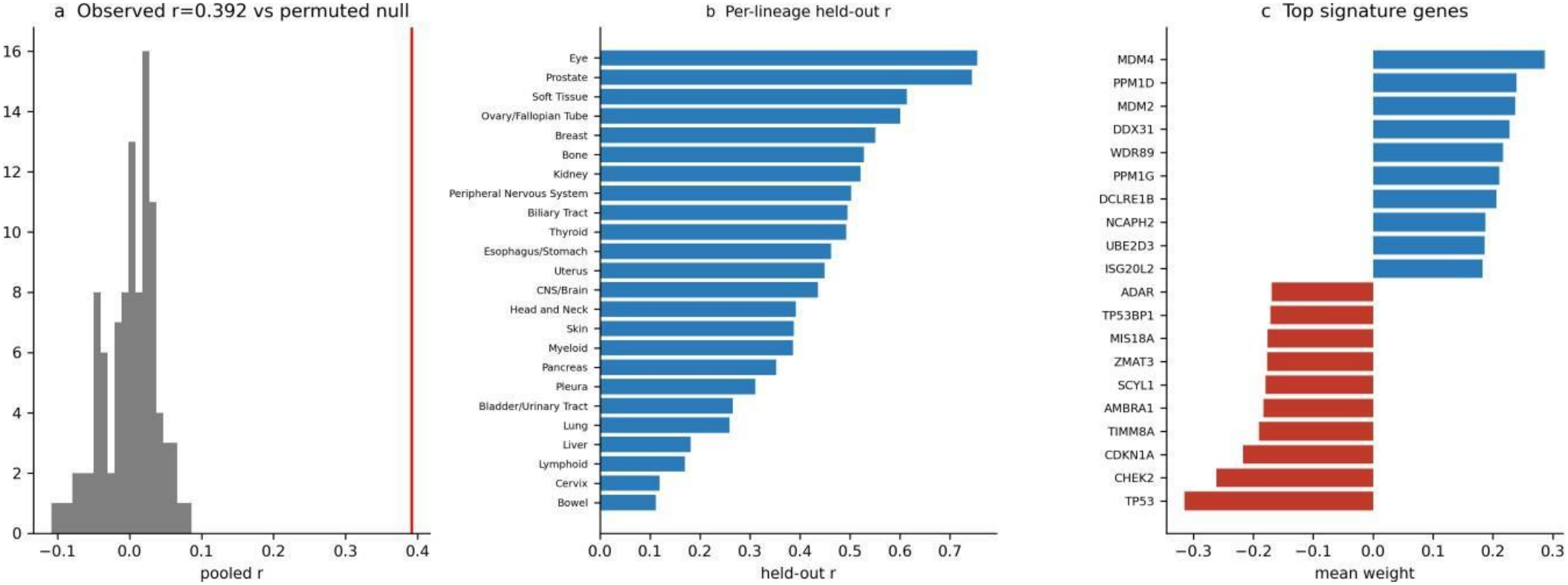
Leave-one-lineage-out validation against a full-procedure null, shown for the burden signature. **a**, Pooled held-out r (red line) against the null distribution from 300 within-lineage permutations of the full leave-one-lineage-out (LOLO) procedure. **b**, Held-out r in each of the 24 lineages. **c**, The ten genes with the largest positive (blue) and negative (red) mean signature weights.

We ask six questions of the test signature. First, does a burden signature transfer to unseen lineages, and which genes carry it? Second, does it survive removal of a p53 axis, and is it specific to gains? Third, is it explained by the copy number of the genes themselves? Fourth, how much of it is independent of gene expression? Fifth, independently of burden, is the within-lineage relation between a gene’s copy number and its dependency conserved across tissues, and how much of that is expression-independent? Sixth, how much of the signal, and of published genome-state dependencies, overlaps with WGD, ploidy, aneuploidy and p53 status? We find that the signature transfers in every lineage and is dominated by p53-pathway genes; that a third to a half of the burden signature, and most of the conserved copy-number slope, is carried by genes that are not expressed; that matching on dependency variance puts the expression-independent share of the burden signal at 57 to 73%, with a plateau across low expression and a rise only in moderately to highly expressed genes; that the p53-adjusted gain-derived component is absent from unexpressed genes but present in expressed genes; that the expression-independent signal also appears in RNA interference and so does not require Cas9 cutting; that most of the unexpressed-gene signal, and more than half of the matched-gene signal, is shared with line-level genome state in both CRISPR and RNAi; that published WGD and aneuploidy gene lists share more of their association with this axis than matched random genes do; and that scoring with expressed genes only is a usable correction. We also test whether unexpressed-gene profiles share structure between CRISPR and RNAi.

## METHODS

### Data

We used DepMap release 26Q3 [22], which contains CRISPR gene effect data (CRISPRGeneEffect.csv), relative copy-number data (OmicsCNGeneWGS.csv; diploid = 1) and model annotation data (Model.csv; OncotreeLineage). Gene-effect scores were derived from the Chronos model, which includes a copy-number term for Cas9 cutting [39]. We kept a total of 1,203 cell lines across 24 lineages, each lineage having at least 10 lines, and we included about 17,400 genes. Missing values were below five percent and were filled with the median value. Expression data measured as log2(TPM+1) from the release were used to define the gene sets that follow. We combined DEMETER2 gene-dependency scores [42] with DepMap TP53 mutation calls for cross-screen analyses. Ploidy, whole-genome duplication, aneuploidy and p53 variables were used in the line-state analyses, while we did not use any gene-position data.

### Burden and loads

For line *i* with relative copy number CN_ig_ over *G* genes, burden is given by equation (1). Gain load is the mean of max(CN − 1, 0) and loss load the mean of max(1 − CN, 0). The gain-specific variable is the gain load residualized on the loss load within lineage. All variables and genes were z-scored within lineage.

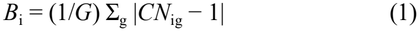

### Signatures and leave-one-lineage-out transfer

For a held-out lineage *L*, the weight *w*_g_ of gene *g* is the mean, over the 23 other lineages, of the within-lineage Pearson correlation between its z-scored gene effect and the z-scored variable. The signature score of line *i* in *L* is the weighted sum in equation (2), where *z*_ig_ is the z-scored gene effect, and the held-out r is its Pearson correlation with the variable within *L*. The pooled r is the mean over lineages weighted by the number of lines.

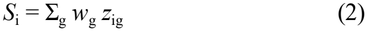

### Permutation null

The variable was shuffled among lines within each lineage and the full LOLO procedure, including weight learning, was repeated. We ran 300 permutations, so the smallest attainable p value is 1/301 (0.0033) [36]. A result passed if it exceeded the effect-size floor and the null maximum, had p < 0.01, and was positive in at least 60 to 70% of lineages.

### p53 adjustment

The axis is the mean z-score of TP53, CHEK2, CDKN1A, ZMAT3 and TP53BP1 minus the mean z-score of MDM2, MDM4, PPM1D, USP28 and USP7. It was regressed out of every gene within lineage, and the ten axis genes were dropped. CHEK2 and ZMAT3 were added after inspection of the burden signature.

### Gene-level artefact control

We computed the Spearman correlation between signature weights and each gene’s mean gain over 17,402 genes. We then removed, by linear regression within lineage, the effect of each gene’s own copy number on its gene effect and repeated the analysis with and without p53 adjustment.

### Own-copy-number slope

The slope *s*_g*l*_ is the within-lineage Pearson correlation between the gene effect and the relative copy number of gene *g* in lineage *l*. Of 17,358 genes, 44 known oncogenes and lineage factors were excluded. For each held-out lineage *L*, the mean slope over the other lineages (the reference slope) was compared with *s*_gL_ across genes by Spearman correlation (equation 3), and values were pooled as above. The null shuffled the pairing of copy number and gene effect within lineage. The analysis was repeated after p53 adjustment.

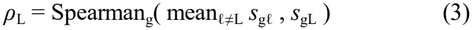

### Expression-null control

Genes were stratified according to their log2(TPM+1) expression. Unexpressed genes were those whose 95th percentile of log2(TPM+1) across lines was below 0.5 (n = 2,275). Constitutively expressed genes were those whose 5th percentile was above 2.0 (n = 6,493). A corresponding subset of expressed genes (n=2,261) was then identified so that it possessed a similar distribution of two copy number characteristics to the non-expressed genes. These were: lineage relative copy number standard deviation (separated into 8 quantile groups); and mean gain (separated into 4 groups). The cut-points for these quantile groups were calculated using both the non-expressed and expressed genes together. The leave-one-lineage-out procedure was repeated, with scoring for each of four gene subsets: all genes, unexpressed genes, expressed genes and the matched expressed genes. Scoring was undertaken for burden, gain and p53-corrected gain. As individual gene weights are learnt independently, analysing a particular gene subset simply affects the composition of genes contributing to the score. As previously, the permutation null distribution was generated by permuting 300 times. Pre-defined cut-offs were used. There was no differential analysis of oncogenes. Control experiments were also carried out. Here, a version of the pipeline was run on 18,086 genes. Following removal of 10 p53-axis associated genes, 18,076 genes were analysed.

### Expression-independence index

The expression-independence index is the ratio of the pooled held-out correlation in unexpressed genes to that in expression-matched expressed genes. We also report the ratio of squared correlations. Both are rough, because correlations are not variance fractions and unexpressed genes have less true dependency variance.

### Slope control and excess analysis

The own-copy-number slope analysis was repeated within the same expression classes. To estimate the expression-independent baseline, a gradient-boosted regression model (HistGradientBoostingRegressor; depth 3, 150 iterations, learning rate 0.05, minimum 30 samples per leaf) was trained on unexpressed genes only to predict each gene’s conserved slope (its mean over lineages) from eight copy-number features: mean within-lineage standard deviation, mean gain, mean loss, mean relative copy number, the fractions of lines above 1.3 and below 0.7, the 5th to 95th percentile range and the maximum. Its five-fold cross-validated Spearman correlation was 0.104. The excess of an expressed gene is its conserved slope minus the model’s prediction. Excess in a complex was compared with excess in other expressed genes by Mann–Whitney test, with Benjamini–Hochberg correction across 12 complexes (mitochondrial ribosome, cytosolic ribosome, proteasome, translation initiation, spliceosome, RNA polymerase, nuclear pore, chaperonin, tRNA synthetases, kinetochore and mitosis, cohesin and condensin, replication), each defined by gene-symbol patterns and requiring at least eight expressed genes.

### Variance-matched index and expression dose-response

These analyses used a third implementation of the pipeline on lines with CRISPR, copy-number and expression data in lineages of at least 10 lines (1,197 lines, 24 lineages) and 18,022 genes, after median filling of missing gene-effect and copy-number values, setting missing expression to zero and dropping 64 genes without a usable value. These cohort sizes differ slightly from the primary and control pipelines because of differences in line and gene filtering. Unexpressed (2,258) and constitutively expressed (6,474) genes were defined as above. Dependency variance was the mean within-lineage standard deviation of a gene’s unscaled gene effect. For the copy-number-matched comparison, expressed genes were drawn to match the unexpressed set on copy-number variability and mean gain (8 quantile bins each, defined on the unexpressed set). For the variance-matched comparison (1,884 genes), dependency variance was added as a third feature (4 quantile bins per feature). For the dose-response, genes were split into six bins by quantiles of median log_2_(TPM+1) across lines; bins 1 to 5 were subsampled to match the joint distribution of copy-number variability, mean gain and dependency variance in bin 0 (4 quantile bins per feature, defined on bin 0), and bin 0 was used unmatched as the reference. Each gene set was scored with the leave-one-lineage-out procedure and a 300-permutation null of the full procedure. A straight line was fitted to r against median expression for description only.

### Line-level baseline test

For each line, the baseline was the mean gene effect over unexpressed genes. We computed its within-lineage correlation with burden, and the correlation between each gene’s copy-number tracking of burden and its conserved slope. We then regressed the baseline, or the baseline and burden, out of every gene’s effect within lineage, recomputed the slopes and repeated the leave-one-lineage-out slope analysis. For the burden signature, the baseline (z-scored within lineage) was regressed out of every gene within lineage in the way the p53 axis was, and the expression-null control was repeated for burden and the gain-specific variable with a new set of 300 permutations. The baseline is computed from gene effects only, so it does not depend on the permuted variable.

### Line-state decomposition

The decomposition used 879 lines for CRISPR and 354 lines in 17 lineages for DEMETER2. Analyses were within lineage. Held-out burden correlation was recomputed after removing line-level covariates, and the loss was expressed as one minus the ratio of the correlation after removal to that before. In CRISPR, covariate sets were p53 activity with TP53 mutation; all added line-level covariates with ploidy and WGD; and screen batch, library and screen days, the last compared with random covariates. In RNAi, ploidy, WGD, aneuploidy and p53 were removed. Never-expressed genes were those not expressed in any line (n = 320), matched on copy-number gain and variability.

### Published-list reanalysis

Gene lists were taken from studies of whole-genome doubling [35] and aneuploidy [30]. For each gene, the within-lineage correlation of dependency with the target variable was computed before and after removing the other line-state variables (partial correlation). List means were compared with 300 to 2,000 random gene sets matched on mean dependency, and uncertainty was estimated by bootstrapping genes. The retained fraction is the ratio of the partial to the base mean correlation. Percentage losses are calculated from the mean correlations in Table 13.

### RNA interference replication

DEMETER2 combined gene-dependency scores [42] were mapped to DepMap model identifiers. The analysis used 480 lines with data in all inputs, in 17 lineages with at least 10 lines, and 5,698 genes shared by both screens with less than 10% missing DEMETER2 values (480 unexpressed, 2,394 constitutively expressed). Both screens were analysed on the same lines and genes with the leave-one-lineage-out procedure and within-lineage permutation null described above. The line-level baseline was the mean gene effect over unexpressed genes in each screen.

### Cross-screen shared structure

Within each lineage, unexpressed-gene profiles from each screen were standardized, covariates were removed by linear regression, and the first *k* principal components were retained (*k* = 1 and 3). The top canonical correlation between the CRISPR and RNAi components was pooled across lineages, weighted by line number. The null permuted the pairing of lines within lineage (1,000 permutations, shared across conditions). Covariates were the p53-axis scores from each screen, burden, and TP53 status (mutant if a damaging or hotspot mutation was called). Each removal was compared with 100 draws of the same number of Gaussian random covariates. Lineage counts compare each lineage with its own null 95th percentile.

### Dependency scores in the two screens

CRISPR gene effects were estimated with Chronos [39]. RNAi dependencies were DEMETER2 scores, from a hierarchical model that combines large-scale short hairpin RNA screens and accounts for seed-related off-target effects and differences in screen quality [42]. The two scores are on different scales, so every gene was standardized within lineage before weights or components were computed, and the screens were compared through correlations, not raw values.

### Canonical correlation

For lineage *L*, let **U** and **V** hold the first *k* principal-component scores of the residualized CRISPR and RNAi matrices. The statistic is the largest correlation between a linear combination of the columns of **U** and one of the columns of **V**. It is computed within lineage and averaged with weights equal to line number. Because canonical correlation is optimized within each sample, its expected value under no association is above zero and rises with *k* and with smaller lineages; it is therefore interpreted only against the permutation null.

## RESULTS

### Cohort and design

We analysed CRISPR gene-effect scores and relative copy number for 1,203 cell lines from 24 lineages, each with at least 10 lines, covering about 17,400 genes. Burden, the mean absolute deviation of relative copy number from diploid, had a median of 0.224 and ranged from 0.037 to 0.437 across lines. We also computed a gain load and a loss load, which were correlated within lineage (r = 0.556). Every variable and every gene was z-scored within lineage, so that differences in mean burden or mean dependency between tissues cannot drive a result. For each lineage, we predicted a weight for each gene from all the other 23 lineages, and then scored the held-out lineage with those weights (Methods). Pooled values are averages of the results by lineage (lineage number corresponds to the number of lines). It was tested for significance with a null in which the variable was reshuffled within lineage and the whole leave-one-lineage-out (LOLO) procedure, including weight learning, was repeated 300 times. The results are presented as a calibration, held-out validation of a test signature, adjustment and gene-level controls, the unexpressed-gene control with its variance-matched and dose-response refinements, and a second perturbation modality, tests of the source of the expression-independent component, and the line-state decomposition and its application to published gene lists.

### Held-out validation: a p53-status signature predicts burden in unseen lineages

Pooled across lineages, the held-out correlation between signature score and burden was r = 0.392 (Fig. 1a). The null had a mean of −0.0003 and a maximum of 0.089, so the observed value exceeded every permutation (p = 0.0033, the floor for 300 permutations [36]). Prediction was positive in all 24 lineages, from r = 0.112 in bowel to 0.755 in eye (Fig. 1b). The lineages with the highest correlations were eye, prostate, soft tissue and ovary/fallopian tube, and those with the lowest were bowel, cervix, lymphoid and liver. The signature was dominated by the p53 pathway (Fig. 1c and Table 2). TP53, CHEK2, CDKN1A, ZMAT3 and TP53BP1 carried negative weights, and MDM2, MDM4 and PPM1D carried positive weights. TP53 had the largest negative mean weight (about −0.32) and MDM4 the largest positive (about +0.29). A negative weight means that stronger dependency on the gene (loss of fitness on its removal) accompanies higher burden, and a positive weight means that dependence on the gene accompanies lower burden. Lines with intact p53 signalling are expected to gain fitness when TP53 is lost and to require MDM2 and MDM4, and they are also the lines expected to have a quiet genome [13,16]. We therefore read this component as a p53-status axis. Other genes in the top ranks, such as the centromere-licensing factor MIS18A and the condensin II subunit NCAPH2, are linked to chromosome segregation and genome maintenance, which suggests that the signature contains information beyond p53 that is not separated at this stage.

### Gain- and loss-derived burden both transfer

To ask whether the signature reflects gained or lost material, we split burden into a gain load (the mean of max(CN − 1, 0)) and a loss load (the mean of max(1 − CN, 0)). Because the two are correlated, we defined a gain-specific variable as the gain load residualized on the loss load within lineage. The gain-derived signature transferred to held-out lineages (r = 0.197; null maximum 0.108; positive in 22 of 24 lineages; Table 1). The loss-derived signature transferred as well (r = 0.159; null maximum 0.100; 21 of 24 lineages). The dependency state is therefore not specific to gains, and we treat the gain-specific analysis as a control that isolates the shared component.

**Table 1.** Leave-one-lineage-out transfer across analyses. Pooled r is the line-weighted mean of held-out correlations (Spearman for the slope analyses). Null max is the largest value in 300 within-lineage permutations of the full procedure. “Lineages +” counts lineages with positive held-out correlation (of 24). Every observed value exceeds its null maximum (p = 0.0033, the floor for 300 permutations).

| **Analysis** | **Pooled r** | **Null max** | **Lineages +** |
|---|---|---|---|
| Burden | 0.392 | 0.089 | 24/24 |
| Gain-derived | 0.197 | 0.108 | 22/24 |
| Loss-derived | 0.159 | 0.100 | 21/24 |
| Gain-derived, p53-adjusted | 0.165 | 0.121 | 19/24 |
| Gain-derived, own CN removed | 0.192 | 0.107 | 22/24 |
| Gain-derived, own CN removed, p53-adj. | 0.155 | 0.088 | 19/24 |
| Own-CN slope (Spearman) | 0.278 | 0.007 | 24/24 |
| Own-CN slope, p53-adjusted | 0.276 | 0.008 | 24/24 |

### A residual component survives p53 adjustment

We first constructed a p53 axis using the mean z-score of TP53, CHEK2, CDKN1A, ZMAT3 and TP53BP1, and, after regressing this from each gene within lineage, we dropped these 10 genes from the analysis. There was only moderate correlation between the axis and the gain-specific variable (r = −0.144). The signature from the gain remained after adjustment (r = 0.165; null maximum 0.121; 19 of 24 lineages, 79%, Table 1). Five lineages did not show positive transfer: uterus, prostate, bowel, kidney and eye, the last two close to zero. Prior to adjustment, lineages of the eye and prostate were some of the most accurately predicted (Fig. 1b) which suggests that the p53 axis carried a large share of the burden signal in these lineages. Lineages with the highest adjusted transfer were bladder/urinary tract, biliary tract, soft tissue and ovary/fallopian tube.

The residual weights pointed away from p53 (Table 2). Genes with negative weights, whose stronger dependency accompanies higher gain load, included the translation initiation factor EIF2B4, the proteasome subunit PSMD6, the splicing factor SF3B1, the nucleoporin NUP98, the RNA polymerase II subunit POLR2D, the chaperone HSPA6, the ER-associated degradation factor DERL3, and the mitotic factor TROAP. Positively weighted genes included TPRG1L, CNDP2, ACTA1 and SPRING1. The negatively weighted set is consistent with a cellular state in which protein synthesis, folding, degradation and chromosome segregation are under greater load, as expected from the proteotoxic, folding and mitotic stress reported for aneuploid cells [30–34]. This description rests on the top-weighted genes and not on a formal enrichment test (Discussion).

**Table 2.** Genes with the largest signature weights. “Burden” is the full burden signature (Fig. 1c). “Residual” is the p53-adjusted gain-derived signature. Genes are listed from the largest absolute weight in each direction.

| **Signature** | **Weight** | **Genes** |
|---|---|---|
| Burden | Negative | TP53, CHEK2, CDKN1A, TIMM8A, AMBRA1, SCYL1, ZMAT3, MIS18A, TP53BP1, ADAR |
|  | Positive | MDM4, PPM1D, MDM2, DDX31, WDR89, PPM1G, DCLRE1B, NCAPH2, UBE2D3, ISG20L2 |
| Residual | Negative | EIF2B4, TROAP, CHCHD1, RCBTB1, PSMD6, NUP98, POLR2D, SF3B1, DERL3, HSPA6 |
|  | Positive | TPRG1L, CNDP2, ACTA1, SPRING1, LAGE3, NSDHL, COPE, EXOC3L4, ATMIN, ZNF8 |

### The signature is not an artefact of gene-level copy number

A signature of burden might result if genes that are frequently amplified were genes whose Cas9 cutting is toxic [26,27]. There was no relationship between signature weights and the mean gain for 17,402 genes (Spearman ρ = −0.013). After adjusting each gene’s dependency profile within lineage by removing its own copy-number effect, the gain-derived signature was still present (r = 0.192; null maximum 0.107; 22 of 24 lineages; Table 1) as was the gain-derived signature after p53 adjustment (r = 0.155; null maximum 0.088; 19 of 24 lineages; Table 1). The removal was linear and nonlinear copy-number effects are not ruled out (Discussion).

### Own-copy-number dependencies are conserved across lineages

Regardless of burden, we wanted to know if dependency of a gene as a function of copy number is a stable characteristic of the gene. We calculated this slope for each of 17,358 genes after removing the 44 genes known to be oncogenes or lineage factors, and compared the mean slope of 23 reference lineages with the slope of the held-out lineage for each gene (Methods). The pooled LOLO Spearman correlation was 0.278 (null mean −0.0004; null maximum 0.007), and was found to be positive in all 24 lineages (from 0.10 in prostate to 0.42 in lung). It was unchanged after p53 adjustment (r = 0.276; null maximum 0.008; 24 of 24). The reference slope was not strongly related to a gene’s mean dependency (ρ = −0.050) and the mean slope was small and negative (−0.032), meaning that conservation is not just about which genes are needed. Below, genes which are never expressed are used to test whether this is a reflection of gene biology.

### The unexpressed-gene control: unexpressed genes carry part of the burden signature

A knockout of a gene that a line does not express should not change that line’s fitness through loss of gene function, so a dependency signature carried by such genes cannot reflect that function. We repeated the leave-one-lineage-out analysis for only genes that were essentially absent across lines (95th percentile of log2(TPM+1) below 0.5; 2,275 genes), only genes that were constitutively expressed (5th percentile above 2.0; 6,493 genes), and 2,261 expressed genes matched to the unexpressed set on copy-number variability and mean gain (Methods; Table 3 and Fig. 2). These control analyses used a separate implementation of the pipeline on 18,086 genes, so their all-gene values differ slightly from those above (burden r = 0.374 against 0.392). Unexpressed genes alone predicted burden in held-out lineages (r = 0.257; null maximum 0.110; 22 of 24 lineages), and matched expressed genes predicted it better (r = 0.466; null maximum 0.111; 24 of 24 lineages). We define an expression-independence index as the ratio of the two correlations. It was 0.55 (0.30 by squared correlation), so roughly a third to a half of the signature does not depend on whether the gene is expressed. Expressed genes alone (r = 0.455) predicted burden better than all genes (r = 0.374). Of the ten p53-axis genes, TP53, CHEK2, TP53BP1, MDM2, USP28 and USP7 fell in the expressed set, and MDM4, PPM1D, CDKN1A and ZMAT3 fell in neither set because their expression was intermediate. The index is refined below by also matching on dependency variance.

**Table 3.** Expression-null control (control pipeline). r is the line-weighted mean held-out correlation, null max is the largest value in 300 within-lineage permutations of the full procedure, and “Lineages +” counts lineages with positive held-out correlation (of 24). Unexpressed: 95th percentile of log_2_(TPM+1) below 0.5 (2,275 genes). Expressed: 5th percentile above 2.0 (6,493). Matched: 2,261 expressed genes matched to the unexpressed set on copy-number variability and mean gain. All: 18,086 genes (18,076 after p53 adjustment). Every row had p = 0.0033 (the floor for 300 permutations) except unexpressed p53-adjusted (p = 0.040).

| **Analysis** | **Genes** | **r** | **Null max** | **Lineages +** |
|---|---|---|---|---|
| Burden | All | 0.374 | 0.103 | 24/24 |
|  | Unexpressed | 0.257 | 0.110 | 22/24 |
|  | Expressed | 0.455 | 0.104 | 24/24 |
|  | Matched | 0.466 | 0.111 | 24/24 |
| Gain-specific | All | 0.192 | 0.101 | 21/24 |
|  | Unexpressed | 0.102 | 0.098 | 17/24 |
|  | Expressed | 0.238 | 0.104 | 23/24 |
|  | Matched | 0.247 | 0.102 | 24/24 |
| Gain-specific, p53-adj. | All | 0.152 | 0.099 | 16/24 |
|  | Unexpressed | 0.068 | 0.115 | 14/24 |
|  | Expressed | 0.195 | 0.096 | 23/24 |
|  | Matched | 0.199 | 0.104 | 22/24 |

**Fig. 2.**
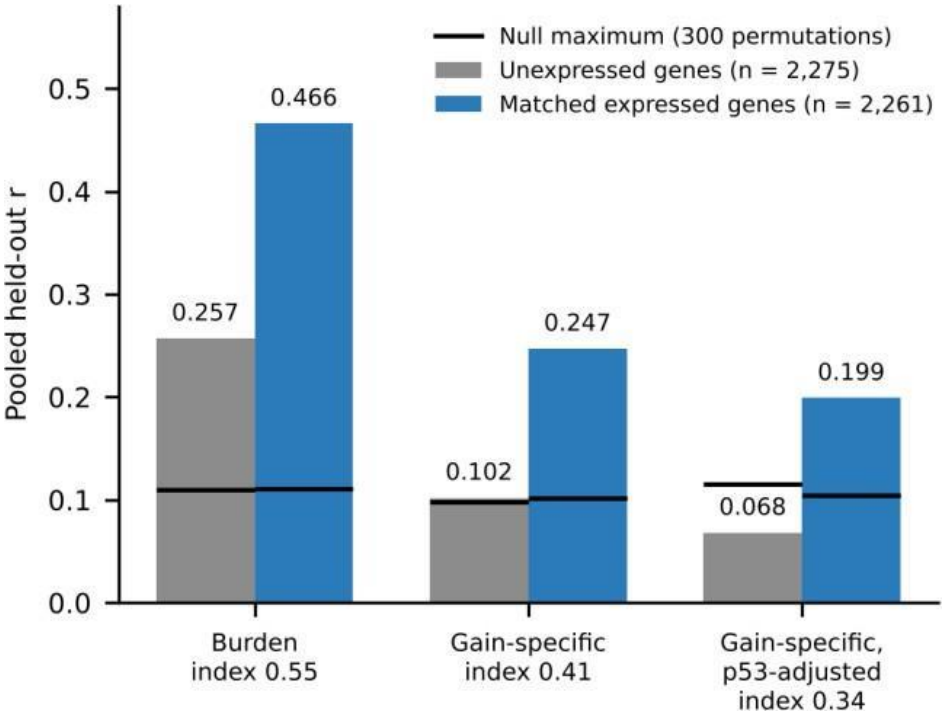
Expression-null control. Pooled held-out r for unexpressed genes (grey) and expression-matched expressed genes (blue) for burden, gain-specific burden and p53-adjusted gain-specific burden. Black bars mark the maximum of the corresponding 300-permutation null. The index is the ratio of the unexpressed to the matched-expressed correlation.

### The p53-adjusted residual is absent from unexpressed genes

For the gain-specific signature before p53 adjustment, unexpressed genes were close to the null (r = 0.102; null maximum 0.098; 17 of 24 lineages) and matched expressed genes transferred (r = 0.247; 24 of 24 lineages). After p53 adjustment, unexpressed genes did not exceed the null maximum (r = 0.068; null maximum 0.115; 14 of 24 lineages; p = 0.040), whereas matched expressed genes transferred (r = 0.199; null maximum 0.104; 22 of 24 lineages) and so did expressed genes as a whole (r = 0.195; null maximum 0.096; 23 of 24 lineages). The expression-independence index fell from 0.55 for burden to 0.41 for the gain-specific signature and 0.34 for the p53-adjusted gain-specific signature. In this implementation the all-gene p53-adjusted signature was positive in 16 of 24 lineages (r = 0.152), against 19 of 24 in the primary pipeline, and restriction to expressed genes raised the count to 22 or 23. This shows where the residual signal lives. It does not show which functions carry it.

### Most of the conserved copy-number slope is expression-independent

We used the same control for the own-copy-number slope. The conservation of the slope was almost as high in unexpressed genes as in matched expressed genes (leave-one-lineage-out Spearman r = 0.259 against 0.324; null maximum 0.015). The pooled difference was 0.065, and 22 of 24 lineages had expressed genes that were higher. The direction of the mean slope was more negative in the unexpressed genes (−0.029) compared to the expressed genes (−0.020), as expected when copy-number bias persists in the gene-effect scores after Chronos correction [26–28,39]. By itself, copy-number features proved not to be very good at predicting the unexpressed-gene slope (five-fold cross-validated Spearman 0.104). We then subtracted a line-level baseline (mean over unexpressed genes) which was correlated with burden within the lineage (mean r = −0.147). After removing the baseline or baseline and burden, the correlations remained almost the same (unexpressed genes 0.257 and 0.255; expressed genes 0.325 and 0.319). A burden-linked line-level shift therefore does not explain the conserved slope, and the extent to which a gene’s copy number tracked burden predicted its slope only weakly (Spearman 0.100 in unexpressed and 0.045 in expressed genes).

### The line-level baseline does not explain the burden signature

The same baseline removal was performed on the burden signature (Methods; Table 4). Even when the baseline was regressed out of each gene within lineage, there was still a correlation between unexpressed and burden (r = 0.230; null maximum 0.086; 22 of 24 lineages) compared to r = 0.446 for matched expressed genes (24 of 24 lineages). The expression-independence index was 0.55 (0.30 by squared correlation) before removal and 0.52 (0.27 by squared correlation) after removal. Removal reduced the correlation by 0.02 to 0.03 in each of the gene sets (all genes 0.374 to 0.353; expressed 0.455 to 0.436; matched 0.466 to 0.446); so it removed a little real signal as well as a little artefact. For the gain-specific signature, unexpressed genes had r = 0.092 after removal (versus 0.102 before; null maximum 0.109; 18 of 24 lineages), and matched expressed genes continued to transfer (r = 0.232 versus 0.247 before). The baseline therefore carries little of the expression-independent burden signal. The null maxima differ slightly from those in Table 3 because this analysis used a new set of 300 permutations.

**Table 4.** Effect of removing the line-level baseline on the expression-null control. Before is r from Table 3. After, null max and “Lineages +” come from a rerun in which the baseline (the mean gene effect over unexpressed genes, z-scored within lineage) was regressed out of every gene within lineage, with 300 new permutations of the full procedure. Gene sets as in Table 3.

| **Analysis** | **Genes** | **Before** | **After** | **Null max** | **Lineages +** |
|---|---|---|---|---|---|
| Burden | All | 0.374 | 0.353 | 0.082 | 24/24 |
|  | Unexpressed | 0.257 | 0.230 | 0.086 | 22/24 |
|  | Expressed | 0.455 | 0.436 | 0.094 | 24/24 |
|  | Matched | 0.466 | 0.446 | 0.100 | 24/24 |
| Gain-specific | All | 0.192 | 0.175 | 0.091 | 20/24 |
|  | Unexpressed | 0.102 | 0.092 | 0.109 | 18/24 |
|  | Expressed | 0.238 | 0.225 | 0.081 | 23/24 |
|  | Matched | 0.247 | 0.232 | 0.079 | 22/24 |

### Matching on dependency variance raises the artefact estimate

The index above compares genes with little true dependency variance—these are unexpressed genes, with a median within-lineage standard deviation of gene effect 0.117— to genes that have more variance, the expressed genes, with a value of 0.161. This comparison could be biased in either direction. Therefore, we reran the control in an implementation, using 1,197 lines and 18,022 genes, of which 2,258 were unexpressed and 6,474 were constitutively expressed (see Methods). We matched the expressed genes to the unexpressed set based on copy-number variability, mean gain and also dependency variance, resulting in 1,884 matched genes.

Unexpressed genes predicted burden at r = 0.255 (null maximum 0.091; 21 of 24 lineages), against 0.451 for genes matched on copy number alone (index 0.57, close to the 0.55 above) and 0.350 for genes also matched on dependency variance (null maximum 0.089; index 0.73, or 0.53 by squared correlation). The gain-specific signature followed the same pattern: unexpressed genes were barely above the null (r = 0.100; null maximum 0.094; 17 of 24 lineages), and the indices were 0.44 with copy-number matching (matched r = 0.230) and 0.54 with variance matching (matched r = 0.184; null maximum 0.091). Part of the earlier gap between expressed and unexpressed genes was therefore a difference in dependency variance, and the burden index lies between 0.57 and 0.73. Because dependency variance partly reflects real dependency, we read variance matching as an upper bound on the artefact share.

### The expression-independent signal is flat across low expression

To ask how the signal changes with expression itself, we split genes into six bins of median expression and subsampled bins 1 to 5 to match the lowest bin on copy-number variability, mean gain and dependency variance (Methods; Table 5 and Fig. 3). Burden r was flat across the three lowest bins (0.263, 0.266 and 0.258; median log_2_(TPM+1) 0.0, 0.1 and 1.5; 21 to 23 of 24 lineages) and rose only in the three highest (0.341, 0.373 and 0.374; median 3.3, 4.5 and 6.1; 24 of 24 lineages). The expression-independent component was therefore about 0.26 (mean of the three lowest bins, 0.262), and genes expressed at moderate to high levels added about 0.10 (mean of the three highest, 0.363). The gain-specific signature looked the same. The correlation coefficient r ranged from 0.094 to 0.101 in the three bins, only 0.002 to 0.011 above the null maximum values of 0.089 to 0.093 and was positive in 15 to 18 of 24 lineages. In the three highest bins, r was 0.150, 0.199 and 0.186, occurring in 18, 22 and 22 of 24 lineages. When we fitted a line to r versus median expression, the intercepts were 0.257 for burden and 0.093 for the gain-specific signature, values close to the lowest-bin numbers. However, the relationship looks like a plateau followed by a step rather than a straight line, so we do not read the slope. Thus, the expression-independent signal reaches beyond genes that are never expressed, into genes with a median log2(TPM+1) of up to roughly 1.5.

**Table 5.**
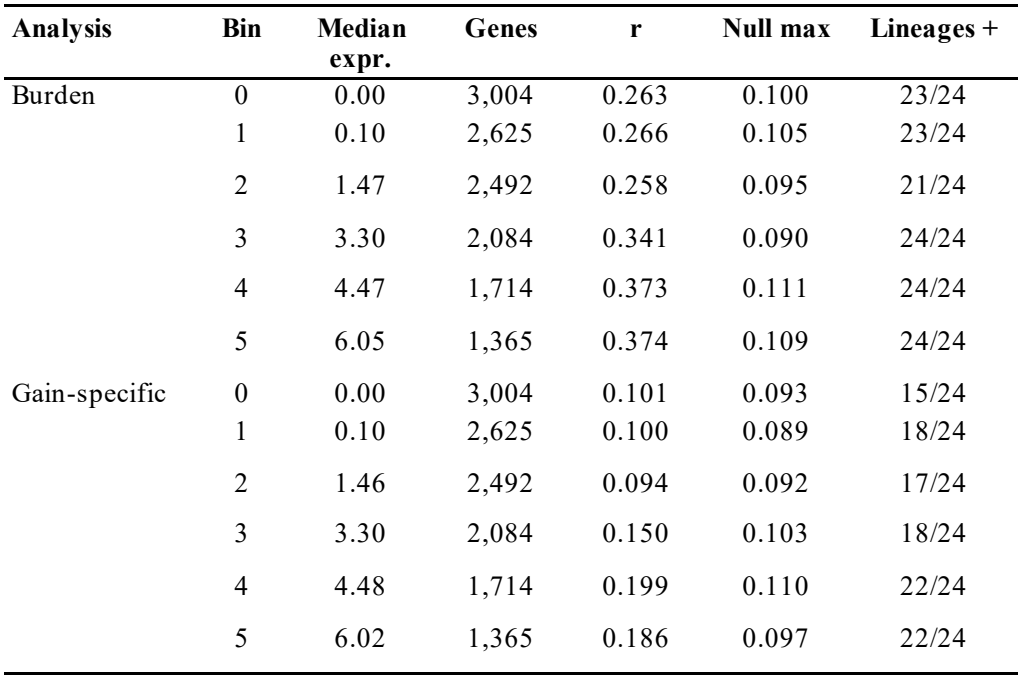
Held-out transfer by expression bin at matched copy-number features and dependency variance. Genes were split into six bins of median log_2_(TPM+1); bins 1 to 5 were subsampled to match the joint distribution of copy-number variability, mean gain and dependency variance in bin 0, which is the unmatched reference. r is the line-weighted mean held-out correlation, null max is the largest value in 300 within-lineage permutations of the full procedure, and “Lineages +” counts lineages with positive transfer (of 24). Median expression is the median of the bin’s median log_2_(TPM+1) after matching.

**Fig. 3.**
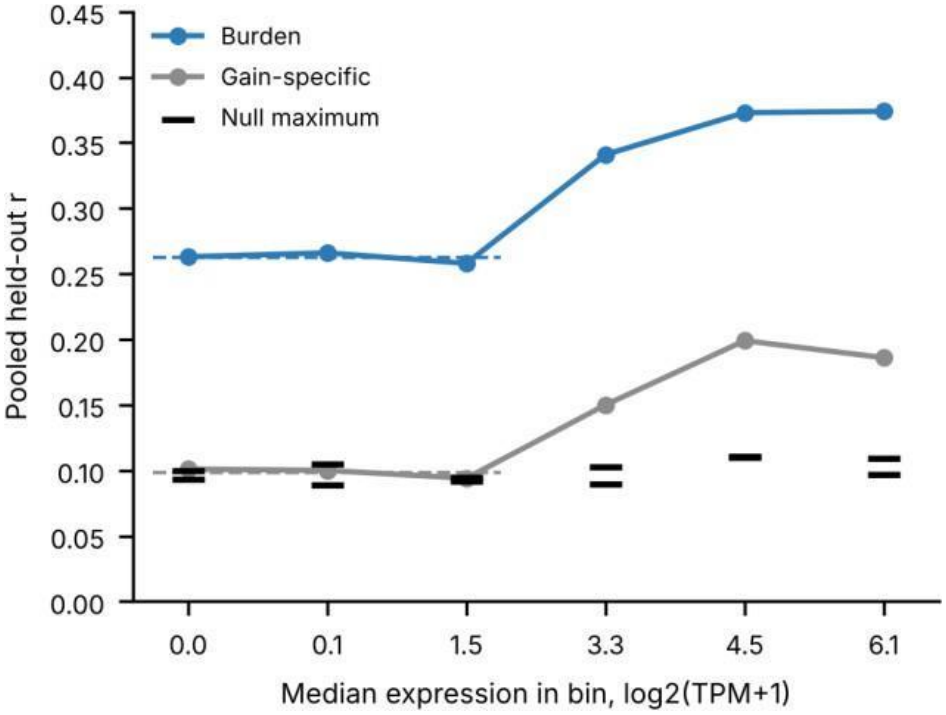
Held-out transfer rises with expression only above a plateau. Pooled held-out r for the burden and gain-specific signatures in six expression bins matched to the lowest bin on copy-number variability, mean gain and dependency variance. Black bars mark the maximum of each analysis’s 300-permutation null (0.089 to 0.111). Dashed lines show the mean r of the three lowest bins (burden 0.262; gain-specific 0.098).

### A small excess in expressed genes concentrates in two complexes

To see what expressed genes add beyond this baseline, we took each expressed gene’s conserved slope and subtracted the value that a model, trained only on unexpressed genes, predicted from copy-number features. The remaining excess was positive for mitochondrial ribosome genes: 76 genes with a median excess of 0.052 versus 0.001 for other expressed genes (FDR < 0.001). It was also positive for nuclear pore genes: 20 genes with a median excess of 0.092 versus 0.001 (FDR < 0.001). For the ten complexes we tested—such as the cytosolic ribosome, proteasome and spliceosome—the excess did not differ from other genes (FDR > 0.14). The two enrichments were unchanged after removal of the line-level baseline (medians 0.048 and 0.093; p < 3 × 10^−6^). The sign is positive, meaning weaker dependency at higher copy number, which is the opposite of dosage sensitivity. Because the baseline model explained little of the slope, the excess is close to the raw conserved slope minus a near-constant, so we treat the complex-level result and not the per-gene values as the finding.

### Expression-restricted scoring is a usable correction

Scoring held-out lineages with expressed genes only raised transfer for every signature (Table 3): burden from r = 0.374 to 0.455, the gain-specific signature from 0.192 to 0.238, and the p53-adjusted gain-specific signature from 0.152 (16 of 24 lineages) to 0.195 (23 of 24 lineages). Together with the expression-independence index, this needs only the dependency, copy-number and expression matrices. It removes a component that cannot reflect gene function, but it does not explain that component, and it cannot separate removal of artefact from selection of genes with more true dependency variance (Discussion).

### The p53 axis and the burden signature replicate in RNA interference

We repeated the analysis on DEMETER2 gene-dependency scores [42] and on CRISPR for the same 480 lines in 17 lineages, using 5,698 shared genes, 480 of them unexpressed. The all-gene burden signature transferred in RNAi (r = 0.373; null maximum 0.132; 16 of 17 lineages) and in CRISPR (r = 0.320; null maximum 0.145; 15 of 17; 100 permutations). All nine p53-axis genes we tested had weights with the same sign and about the same magnitude. For example, TP53 had weights −0.291 and −0.280 in CRISPR and RNAi, CHEK2 had −0.309 and −0.288, MDM2 had +0.265 and +0.275 and MDM4 had +0.304 and +0.284. The p53-axis scores were consistent between the two screens, with a correlation of ρ = 0.534, above the null maximum of 0.161 and a p-value of 0.001.

### An expression-independent burden signal arises without DNA cutting

Unexpressed genes predicted burden in RNAi with r = 0.295, above the null maximum of 0.185 and this held in 15 of 17 lineages (see Table 6). In CRISPR, using a subset, the signal was borderline: r = 0.151, below the null maximum of 0.171 and present in 14 of 17 lineages. The weights that the two screens learned did not agree much: the Spearman correlation was −0.06 for unexpressed genes, 0.22 for expression-matched genes and 0.10 for all genes. Regressing out each screen’s line-level baseline changed little (RNAi 0.280; CRISPR 0.170), as did removing both baselines (0.272 and 0.169), and the two baselines were not detectably correlated (ρ = 0.044; p = 0.33). The p53-adjusted gain-specific residual did not replicate in this subset (CRISPR all genes r = 0.001; RNAi matched genes r = 0.096; RNAi unexpressed genes r = 0.063, p = 0.14).

**Table 6.** Burden signature in CRISPR and RNAi on 480 shared lines. r is the line-weighted mean held-out correlation, with the null maximum in parentheses. The unexpressed row used 300 permutations and the other rows 100.

| **Gene set** | **CRISPR r (null max)** | **RNAi r (null max)** |
|---|---|---|
| All | 0.320 (0.145) | 0.373 (0.132) |
| Unexpressed | 0.151 (0.171) | 0.295 (0.185) |
| Matched, copy number | 0.311 (0.158) | 0.361 (0.141) |
| Matched, plus variance | 0.142 (0.139) | 0.385 (0.152) |

### Unexpressed-gene profiles share structure across screens

We next asked whether CRISPR and RNAi profiles of unexpressed genes share structure across lines within lineages (Methods; Table 7). With three components per screen, the pooled canonical correlation was 0.601 (null 95th percentile 0.536; p = 0.001). It persisted after regressing out both p53 axes, burden and TP53 mutation status (r = 0.671; null 95th percentile 0.528; p = 0.001), at the 86th percentile of 100 matched random-covariate draws; 5 of 17 lineages individually exceeded their own null 95th percentile. The leading component alone was weak (r = 0.192; p = 0.044) and fell to the null after removal of the p53 axes and burden (r = 0.133), below all 100 random draws. The leading axis therefore involves p53 or burden, whereas the three-component structure is not explained by linear effects of p53, burden or TP53 mutation.

**Table 7.** Shared CRISPR–RNAi structure in unexpressed genes. Pooled canonical correlation with 1,000 permutations. k is the number of components per screen. Percentile is the position of r among 100 random-covariate draws.

| **Covariates removed** | **k** | **r** | **Null 95th** | **p** | **Percentile** |
|---|---|---|---|---|---|
| None | 1 | 0.192 | 0.189 | 0.044 | — |
| p53 axes, burden | 1 | 0.133 | 0.195 | 0.61 | 0 |
| Plus TP53 | 1 | 0.120 | 0.196 | 0.78 | 0 |
| None | 3 | 0.601 | 0.536 | 0.001 | — |
| p53 axes, burden | 3 | 0.674 | 0.527 | 0.001 | 99 |
| Plus TP53 | 3 | 0.671 | 0.528 | 0.001 | 86 |

### Gene-level weights of the p53 axis in two modalities

Table 8 lists the burden-signature weights of nine p53-axis genes in each screen. TP53, CHEK2, CDKN1A, TP53BP1 and USP28 were negative in both, and MDM2, MDM4, PPM1D and USP7 were positive in both. The largest differences in size were for PPM1D (0.223 in CRISPR and 0.130 in RNAi) and CDKN1A (−0.287 and −0.210). The other seven genes differed by 0.025 or less. Because knockout and knockdown act through different mechanisms, this agreement indicates that the association between burden and dependence on the p53 pathway is a property of the cell lines that both technologies detect.

**Table 8.** p53-axis weights in CRISPR and RNAi. Burden-signature weights on 480 shared lines. ZMAT3 was not available in the shared gene set.

| **Gene** | **CRISPR** | **RNAi** |
|---|---|---|
| TP53 | −0.291 | −0.280 |
| CHEK2 | −0.309 | −0.288 |
| CDKN1A | −0.287 | −0.210 |
| TP53BP1 | −0.196 | −0.218 |
| USP28 | −0.144 | −0.148 |
| MDM2 | 0.265 | 0.275 |
| MDM4 | 0.304 | 0.284 |
| PPM1D | 0.223 | 0.130 |
| USP7 | 0.192 | 0.203 |

### Gain-specific signatures across screens

We compared all three signature variables on the shared lines (Table 9). For burden, the RNAi transfer in unexpressed genes surpassed its null maximum, but the CRISPR transfer did not. For the gain-specific variable, unexpressed genes stayed below the null maximum in both screens: CRISPR had r = −0.012 and RNAi had r = 0.124, though the RNAi value had a permutation p-value of 0.013. After adjusting for p53, neither screen exceeded the maximum for unexpressed genes. The CRISPR transfer of the p53-adjusted signature was close to zero when all genes were used, so the residual that we saw in the full set of 1,203 lines was not seen in this smaller subset of 480 lines and 5,698 genes. The cross-screen results therefore support the burden signature and its p53 component, and do not add support for the residual.

**Table 9.** Three signature variables in two screens. Held-out r on 480 shared lines. Null max and p refer to unexpressed genes (300 permutations).

| **Screen, variable** | **All** | **Unex.** | **CN** | **Var.** | **Null max** | **p** |
|---|---|---|---|---|---|---|
| CRISPR, burden | 0.320 | 0.151 | 0.311 | 0.142 | 0.171 | 0.0066 |
| CRISPR, gain | 0.060 | −0.012 | 0.145 | −0.002 | 0.153 | 0.58 |
| CRISPR, gain, p53-adj. | 0.001 | −0.050 | 0.112 | −0.023 | 0.152 | 0.80 |
| RNAi, burden | 0.373 | 0.295 | 0.361 | 0.385 | 0.185 | 0.0033 |
| RNAi, gain | 0.179 | 0.124 | 0.148 | 0.149 | 0.161 | 0.013 |
| RNAi, gain, p53-adj. | 0.121 | 0.063 | 0.096 | 0.104 | 0.169 | 0.14 |

### Line-level baselines in two screens

We next examined the line-level baseline in each screen (Table 10). The CRISPR baseline showed a negative link to burden (ρ = −0.135; p = 0.004), staying inside the null maximum. The RNAi baseline did not show this link (ρ = 0.014; p = 0.75). Both baselines had a positive link to the p53 axis in the same screen and only the RNAi baseline went beyond its null maximum. When we removed the baselines, the burden transfer stayed similar for all genes, for genes that were not expressed and for matched genes (Table 11). Thus, a small shift for each line is probably not the source of the signal that does not depend on expression in either screen.

**Table 10.** Associations of the line-level baselines. Within-lineage Spearman correlations pooled by lineage size (2,000 permutations).

| **Association** | **ρ** | **Null max \|ρ\|** | **p** |
|---|---|---|---|
| CRISPR vs RNAi baseline | 0.044 | 0.157 | 0.33 |
| CRISPR baseline vs burden | −0.135 | 0.193 | 0.0040 |
| RNAi baseline vs burden | 0.014 | 0.149 | 0.75 |
| CRISPR baseline vs p53 axis | 0.150 | 0.181 | 0.0015 |
| RNAi baseline vs p53 axis | 0.190 | 0.163 | 0.0005 |

**Table 11.** Burden transfer after baseline removal. Held-out r on 480 shared lines. Null max and p refer to unexpressed genes.

| **Screen, removed** | **All** | **Unex.** | **Null max** | **p** | **CN** | **Var.** |
|---|---|---|---|---|---|---|
| CRISPR, none | 0.320 | 0.151 | 0.171 | 0.0066 | 0.311 | 0.142 |
| CRISPR, own | 0.301 | 0.170 | 0.171 | 0.0066 | 0.298 | 0.159 |
| CRISPR, both | 0.302 | 0.169 | 0.156 | 0.0033 | 0.303 | 0.171 |
| RNAi, none | 0.373 | 0.295 | 0.185 | 0.0033 | 0.361 | 0.385 |
| RNAi, own | 0.370 | 0.280 | 0.152 | 0.0033 | 0.362 | 0.383 |
| RNAi, both | 0.367 | 0.272 | 0.164 | 0.0033 | 0.353 | 0.373 |

### Line-level genome state accounts for most of the unexpressed-gene signal

We next asked which properties of a line the burden signal is shared with, using 879 lines in CRISPR. In each lineage, burden linked with WGD (0.55), ploidy (0.36), TP53 mutation (0.28) and p53 activity (−0.29). Removing p53 activity and TP53 mutation cut the signal by 36%. Removing all added covariates plus ploidy and WGD cut the signal by 65%, leaving r = 0.077, just above the null maximum of 0.071 (Table 12 and Fig. 4A). The same removal lowered the signal in matched expressed genes by 54%. Screen batch, library and screen days lowered it by only 3 to 4%, about the level of random covariates. The signature is therefore shared mainly with the genome state of a line and not with these features of how it was screened.

**Table 12.**
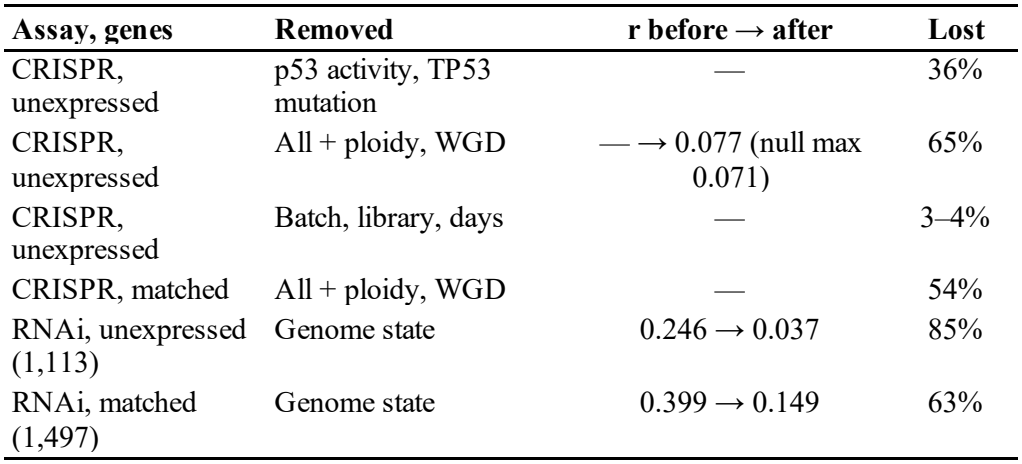
Burden signal removed by line-level covariates. Lost is the share of held-out correlation removed. “All + ploidy, WGD” is all added line-level covariates with ploidy and WGD. Genome state in RNAi is ploidy, WGD, aneuploidy and p53. A dash marks a value not reported.

| **Assay, genes** | **Removed** | **r before → after** | **Lost** |
|---|---|---|---|
| CRISPR, unexpressed | p53 activity, TP53 mutation | — | 36% |
| CRISPR, unexpressed | All + ploidy, WGD | — → 0.077 (null max 0.071) | 65% |
| CRISPR, unexpressed | Batch, library, days | — | 3–4% |
| CRISPR, matched | All + ploidy, WGD | — | 54% |
| RNAi, unexpressed (1,113) | Genome state | 0.246 → 0.037 | 85% |
| RNAi, matched (1,497) | Genome state | 0.399 → 0.149 | 63% |

**Fig. 4.**
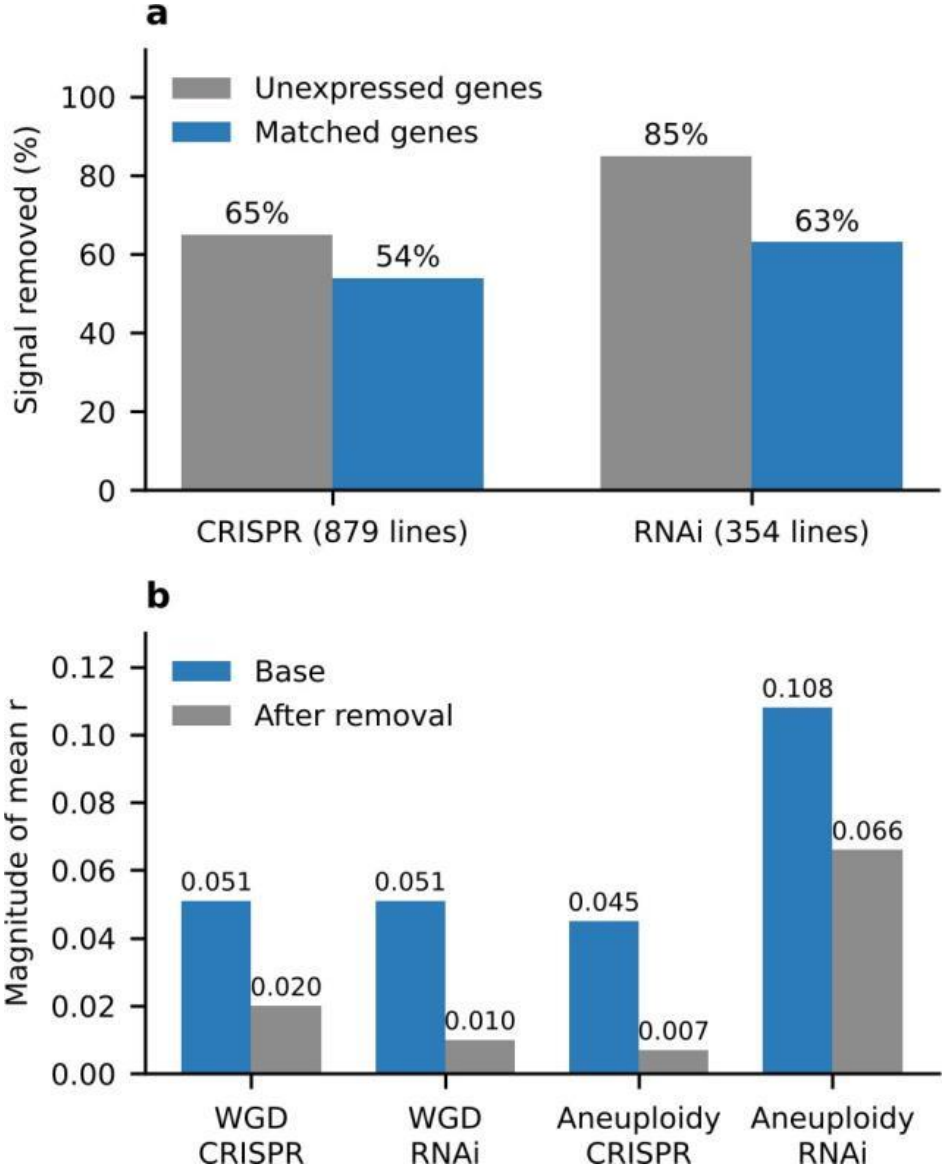
Overlap with line-level genome state. **a**, Share of the burden signal removed by line-state covariates in CRISPR (all added covariates with ploidy and WGD) and RNAi (ploidy, WGD, aneuploidy and p53). **b**, Magnitude of the mean per-gene correlation of published WGD and aneuploidy lists with their target variable, before and after removal of the other line-state variables. All mean correlations are negative.

### Genes never expressed in any line carry the signal

As a stricter control we restricted the score to 320 genes that were not expressed in any line, with matched copy-number gain and variability. These genes predicted burden at r = 0.174, against a null maximum of 0.087, about 80% of the restricted-gene signal (0.219). Expression of the targeted gene in some subset of lines is therefore not needed for the signal.

### The same variables remove the signal without DNA cutting

We repeated the decomposition with DEMETER2 scores for 354 lines in 17 lineages. Unexpressed genes (n = 1,113) predicted burden with r = 0.246 (null maximum 0.150). Removing ploidy, WGD, aneuploidy and p53 dropped that to r = 0.037, an 85% loss. In matched genes (n = 1,497) the link fell from 0.399 to 0.149, a 63% loss (Table 12). The signal exists without Cas9 cutting, and in both assays most of it is shared with the same family of line-state variables. Because every analysis is carried out within lineage, differences between lineages do not account for it. In both assays the proportion removed was larger in unexpressed than in matched genes.

### Published whole-genome doubling and aneuploidy lists overlap with the same axis

We applied the decomposition to gene lists reported as selective dependencies of genome-doubled cells [35] and of aneuploid cells [30]. For each gene we computed its within-lineage correlation with the target variable before and after removing the other line-state variables, compared the list with 300 to 2,000 random gene sets matched on mean dependency, and bootstrapped genes. In all four list-by-assay tests the base correlation was more extreme than in every matched random set, so the published associations were recovered. After removal, the mean correlation fell by 61% (WGD list, CRISPR), 80% (WGD, RNAi), 84% (aneuploidy list, CRISPR) and 39% (aneuploidy, RNAi) (Table 13 and Fig. 4b). The lists lost more signal than random sets in 99 to 100% of resamples. For the WGD list in CRISPR the retained fraction was 0.40 (95% CI 0.18 to 0.59), against 0.98 for matched random genes. About 60% of this WGD-selective signal is therefore shared with ploidy, aneuploidy and p53, compared with almost none for matched random genes.

**Table 13.** Published gene lists before and after removal of other line-state variables. Mean within-lineage correlation with the target variable. Lost is one minus the ratio of partial to base r. The last two columns give the interval of correlation lost by the list and by matched random sets (positive values are loss).

| **List, assay (genes)** | **Base r** | **Partial r** | **Lost** | **List loss** | **Random loss** |
|---|---|---|---|---|---|
| WGD [35], CRISPR (32) | −0.051 | −0.020 | 61% | 0.018 to 0.043 | −0.015 to 0.014 |
| WGD [35], RNAi (31) | −0.051 | −0.010 | 80% | 0.026 to 0.056 | −0.019 to 0.021 |
| Aneuploidy [30], CRISPR (15) | −0.045 | −0.007 | 84% | 0.017 to 0.060 | −0.027 to 0.024 |
| Aneuploidy [30], RNAi (16) | −0.108 | −0.066 | 39% | 0.016 to 0.071 | −0.053 to 0.020 |

These results do not mean that the listed genes are not needed by genome-doubled or aneuploid cells. They show that, across cell lines, a lot of the link that is assigned to one genome-state variable is not unique to it. The original WGD study said its dependencies were due to the increase in chromosome number [35] and ploidy measures part of that. The calibration shows how much overlap there is, something a single-variable comparison does not reveal. In the CRISPR screen, the link of TP53 to aneuploidy dropped from −0.293 to −0.077 after removal, showing that this link mainly acts as a stand-in for mutation status.

### Constructed line-state signatures also reach unexpressed genes

Signatures built directly for aneuploidy, chromosomal instability, WGD, ploidy and p53 status showed 43 to 67% as much excess per-gene correlation in unexpressed genes as in matched genes (mean |r| 0.032 to 0.040, against 0.027 after shuffling). The expression-independent contribution is therefore not particular to the burden variable.

## DISCUSSION

### What the calibration establishes

Held-out transfer shows that burden has a dependency signature that is shared across tissues, and the full-procedure null shows that this cannot be explained by chance. Neither test shows that the signature reflects gene function. The unexpressed-gene control addresses this. Part of the burden signature and most of the conserved copy-number slope, do not depend on whether a gene is expressed. The p53 adjustment reveals that most of the signature follows a p53-status axis. A smaller component that is linked to gain remains in 19 out of 24 lineages. Gene-level controls show that this component is not due to how often a gene is amplified or to its copy-number effect. The burden signature relates to the genome state of a line. The slope relates to each gene. Therefore, these two results are separate. RNA interference reproduces the p53-status axis. It also shows that an expression-independent burden signal does not need DNA cutting. Line-state decomposition explains most of that signal. It overlaps with whole-genome duplication, ploidy changes, aneuploidy and TP53/p53 status in both tests.

### What the calibration shows

Held-out validation, a null that repeats the whole procedure and an unexpressed-gene control address three different questions: whether a signature is shared across tissues, whether it exceeds what chance can produce when the entire pipeline is repeated, and how much of it can arise through gene function at all. For the burden signature the answers were that it transfers in all 24 lineages, that it exceeds every permutation, and that between about a third and nearly three quarters of it (index 0.30 to 0.73) is carried by genes that cannot contribute through function. The comparison also shows why replication alone is not enough. The expression-independent component reappeared in RNA interference, whereas the p53 axis, the part with a clear biological reading, was carried by expressed genes and agreed between the two screens. A signature that transfers, replicates and is dominated by recognizable biology can therefore still contain a sizeable component that is not biology, and a negative control is needed to measure it. The decomposition adds the next step: it shows which measured properties of a line that component is shared with.

### A substantial part of the signature does not depend on expression

Genes that are essentially never expressed carried a clear share of the burden signature (r = 0.257 against 0.466 for matched expressed genes), so a share that ranges from about a third to nearly three quarters of it (0.30 to 0.73), depending on whether the ratio is taken on r or on r^2^ and on whether expressed genes are also matched on dependency variance, cannot arise from loss of gene function. The p53 axis genes are expressed and the axis replicated in RNA interference, and the p53-adjusted residual was absent from unexpressed genes. Most of this component is shared with line-level genome state: removing it took away 65% of the unexpressed-gene signal in CRISPR and 85% in RNAi. Cas9 cutting is not required, because the signal also appeared in RNAi.

Within CRISPR data, residual Cas9 cutting toxicity that the Chronos correction [39] did not remove could still contribute [26–28], although signature weights were unrelated to gene-level amplification (ρ = −0.013), which argues against a simple dependence on how often a gene is amplified. Per-gene properties of the guides, like having perfect-match genomic sites [28], are a second candidate for the rest of the signal and have not been tested yet. A third possibility is a shift in the gene-effect scores. The average effect across never-expressed genes correlated with burden within a lineage (mean r = −0.147). That correlation could, in principle, give every unexpressed gene a shared link to burden. When we removed this baseline from every gene, the unexpressed-gene burden signal changed a little (r = 0.257 to 0.230) and the expression-independence index went from 0.55 to 0.52. The conserved slope stayed the same, so a mean shift per line is not the source. Line-level genome state is different from such a shift: it can move genes in different directions, which a single average over unexpressed genes does not capture. The signal that stays after removal (r = 0.077 in CRISPR, above the null maximum of 0.071) may reflect gene or guide properties or genome-state variation that these covariates do not measure well. The dose-response across expression bins shows that the component is not limited to never-expressed genes. The held-out r stayed the same up to a log2(TPM + 1) of about 1.5 and genes expressed at moderate to high levels added about 0.10. Therefore, the cause is unlikely to depend on a gene being completely silent.

### The calibration and a correction that others can apply

The control yields two quantities that need only a dependency matrix, a copy-number matrix and an expression matrix. The first is the expression-independence index, the ratio of the held-out correlation in unexpressed genes to that in expression-matched expressed genes. It gives a number for how much of a copy-number-linked signal is expression-independent: 0.55 for burden, 0.41 for the gain-specific signature, 0.34 for the p53-adjusted gain-specific signature and 0.80 for the own-copy-number slope. Matching expressed genes on dependency variance as well raised the burden index to 0.73 and the gain-specific index to 0.54 (0.57 and 0.44 in the same implementation with copy-number matching only), so we report the two values as a range. The second is expression-restricted scoring, which improved transfer for every signature we tested (burden 0.374 to 0.455; gain-specific 0.192 to 0.238; p53-adjusted 0.152 to 0.195, with 16 to 23 lineages). There are three limits. The index is a ratio of correlations, not a breakdown of variance. Genes that are not expressed also have little real dependency variance. So matching on copy-number features alone is not a fair comparison. Matching on dependency variance as well addresses this, but it can also strip out real signal, because variance partly reflects real dependency. The two indices therefore bracket the estimate. Expressed genes include more genes with real dependency variance. That means the gain from restriction could come from picking genes as much as from removing artefact. Regressing out a line-level baseline estimated from genes is a further possible correction; it changed the index from 0.55 to 0.52 and also lowered the correlation in expressed genes. A third quantity is the share of signal removed by line-state covariates. It shows how much overlaps with genome state. The matched-random-set comparison, the partial-correlation decomposition and the gene bootstrap used for it work for any DepMap analysis.

### Why a null that repeats the whole procedure matters

Weights are learned from 23 lineages and applied to the 24th, using the same genes, the same normalization and the same correlation structure in every fold. A null that shuffled only the final scores would ignore the weight-learning step and so would understate how large a held-out correlation can be by chance. Repeating the procedure within lineage keeps the correlation structure among genes and lineages intact. It breaks the link between the variable and the dependency profile. All eight analyses in Table 1 beat the maximum of their nulls. The null maxima came from 300 permutations and the p value cannot be smaller than the permutation floor [36]. More permutations would sharpen the p values without changing the conclusions.

### Consequences for users of dependency maps

Users often take agreement between two perturbation technologies as evidence that an association reflects gene function. Genes classed as unexpressed predicted burden in RNAi as well, so replication across technologies does not by itself exclude an expression-independent contribution. Both assays screen cell lines that share genome states, so agreement between them does not remove confounding by those states. We suggest reporting the unexpressed-gene control separately in each screen, together with the agreement of gene weights between screens.

### What a second perturbation modality adds

RNA interference suppresses genes without cutting DNA. The agreement of p53-axis weights across the two screens shows that the dominant component of the signature does not depend on the perturbation technology. Unexpressed genes also predicted burden in RNAi, but their weights showed little agreement with CRISPR, so the sources may differ between assays; seed effects of short hairpin RNAs [42] are one candidate. The three-component structure shared by unexpressed-gene profiles persisted after removal of p53 axes, burden and TP53 mutation status, which points to a further property of the cell lines or of how both screens respond to them. In the separate 354-line analysis, ploidy, WGD, aneuploidy and p53 removed 85% of the unexpressed-gene burden signal in RNAi. Their effect on the three-component structure was not tested, and growth rate remains an untested candidate.

### Reading the cross-screen comparison

Three results bear on the origin of the signal. First, the p53 weights agree across knockout and knockdown, as expected for a biological property of the lines. Second, weights for unexpressed genes do not agree (ρ = −0.06), whereas expression-matched genes agree modestly (ρ = 0.22). A single gene-level mechanism acting in both screens would predict some agreement among unexpressed genes. Third, the multivariate analysis finds shared structure among the same genes. These observations are compatible, because canonical correlation can link different combinations of genes in the two screens, while the weight comparison asks whether the same gene behaves alike. A parsimonious working model is that a property of each line influences many measurements in both screens, through gene-specific responses that differ between technologies. The line-state decomposition identifies genome state as a major part of that property for the burden signal: the same family of variables removes most of it in both screens.

### Differences between the two subsets

The shared analysis uses 480 lines and 5,698 genes, against 1,203 lines and about 17,400 genes in the primary analysis. The number of unexpressed genes fell from 2,275 to 480. The weaker CRISPR result for unexpressed genes in the shared subset may reflect this loss of lines and genes, although the two effects were not separated. Comparisons between screens are therefore made within the shared subset, and the full-cohort results remain the main CRISPR estimates.

### The biological test case: a shared state with a dominant p53 axis

That p53 status accompanies genome instability follows from earlier work [13–15,17]. What the held-out design adds is a way to see how far this is true. The signature that was learned without using a lineage was able to predict its burden in every one of 24 lineages, when a null model that repeated the whole procedure was used. Therefore the connection is not in a few tissues. The size of the effect varied widely (r from 0.11 to 0.76). The two lineages where p53 adjustment removed transfer clearly, eye and prostate, were also the lineages where unadjusted transfer was strongest. This is what we expect if p53 explains most of the burden signal in those tissues. In practice, this means that any analysis that reports a dependency linked to copy-number burden should say whether the link remains after adjustment for p53 status, ploidy and WGD.

### The residual component: proteostasis, translation and mitosis

After p53 adjustment, a gain-associated signal remained. It was not seen in unexpressed genes but was detected in expressed genes (r = 0.068 against 0.199 in matched expressed genes). Highly weighted genes were involved in translation, proteasome function, splicing and mitosis. All of these processes are recognised as being important for aneuploid cells. They contain numerous aberrant stoichiometric proteins which require refolding and removal [31,32,34]. In addition, their autophagic removal is restricted [33]. Aneuploid cells also respond to altered chromosome separation [30]. Included in the remaining genes are those that are involved in all these processes; from translation commencing (EIF2B4), to proteasome function (PSMD6) and endoplasmic reticulum linked protein removal (DERL3) and to the mitotic machinery (TROAP). The analysis demonstrates the presence of a signal but does not infer its significance. As previously, interpretation is based on the highly weighted genes. Several of these (EIF2B4, PSMD6, SF3B1 and POLR2D) are in fact typically broadly essential genes. The weights could also reflect cell proliferation rate and/or the efficacy of screening. The line-state decomposition was applied to the burden signal and to published gene lists, but not to the gain-specific residual.

### What the residual component does and does not show

The residual signal was weaker than the full signature (r = 0.165 against 0.392 in the primary pipeline) and absent in five lineages. In the control pipeline the signal from all genes after p53 adjustment was positive in 16 of 24 lineages and not positive in 8. Therefore the number of lineages for this component depends on how it is implemented. If we look only at expressed genes, the number becomes 22 or 23 of 24. The direction of the signal stayed the same across pipelines. It survived two separate controls in the main analysis. We do not say that the lineages that did not transfer are biologically different. Uterus, prostate and bowel were the three lineages with clearly negative adjusted correlations (values for each lineage are not shown) and smaller lineages have more uncertainty. A formal test of enrichment, such as gene set enrichment [37] that uses signed weights and lineage-aware nulls, would give more solid support to this descriptive reading. We think this is the most direct way to extend this work.

### Gene-level dosage dependencies

The conserved slope is reproducible, but most of it is expression-independent. Unexpressed genes gave r = 0.259 against 0.324 for matched expressed genes, and the mean slope was more negative in unexpressed genes (−0.029 against −0.020), the direction expected if residual copy-number bias remains in the Chronos-corrected scores [26–28,39]. A burden-linked line-level shift did not explain it, and copy-number features alone predicted it poorly (cross-validated ρ = 0.104), which points to a property of individual genes. The small excess in expressed genes, concentrated in mitochondrial ribosome and nuclear pore genes, had a positive sign, meaning weaker dependency with more copies. This is the opposite of dosage sensitivity and fits buffering or over-correction better, so we do not read it as a dosage-driven vulnerability. Single-chromosome gains can also act as tumour suppressors [38], so a negative slope need not imply a dosage-driven vulnerability either. The most negative excess values fell in genes such as E2F3, CRKL, ZNF217 and TFDP1, which lie in regions that are often amplified in cancer. If this reflects driver amplicons that our list of 44 excluded genes missed, that list is incomplete, but we had no gene-position data to check. We therefore describe the slope as reproducible and mostly expression-independent, and make no claim about dosage mechanism. A decisive test would use unamplified, expressed genes with orthogonal perturbation, for example CRISPR interference or RNA interference, in which cutting toxicity does not arise.

### Relation to earlier dependency-map studies

Dependency maps have been used mostly to nominate targets that are specific to a lineage or genotype [22–24], and the usual unit of analysis is a single gene tested against a single feature. Our analysis differs in two ways. The unit is a genome-wide score, so the question is whether a pattern across thousands of genes is shared, and the validation is by exclusion of an entire lineage, so the result cannot depend on lineage-specific structure that is present in both the learning and the test data. The cost of this design is power: with 10 or more lines in the smallest lineages, per-lineage estimates are noisy, and a pooled estimate weights the larger lineages more heavily. The benefit is that a positive result in all 24 lineages, as for the burden signature and the slope, is difficult to explain by a handful of tissues. Unexpressed genes are established negative controls for false-positive dependencies and for copy-number bias correction [43,44]; to our knowledge they have not been used to calibrate a dependency signature. The idea parallels the use of control genes to estimate unwanted variation in expression data [41]. Screens in isogenic aneuploid cells [40] compare aneuploid and diploid cells directly, whereas our design asks whether a signature of burden is shared across lineages and how much of it is expression-independent. Studies of WGD-selective and aneuploidy-selective dependencies [30,35] defined contrasts that our reanalysis shows are partly shared with one another and with ploidy and p53.

### Directions for follow-up

Four extensions follow from the limitations. First, the way that the expression-independent component works can be tested directly. For the part that is not shared with genome state, the next ideas are properties of genes and guides. A guide-level analysis that links each gene’s expression-independent signal to the number of perfect-match sites of its guides would test whether cutting at sites matters. It needs the guide annotation, which was not used here. Because the dose-response shows the component affecting genes with a log2(TPM+1) of up to 1.5, that analysis should include genes that are expressed at low levels as well as genes that are never expressed. Second, the line-state covariates can be applied to the p53-adjusted residual. and compared with synthetic covariates that have the same correlations with burden. This would separate overlap that comes from correlation alone. Third, the residual genes can be tested with a type of perturbation in lines that are grouped by burden. The signature can also be checked on cell lines, on an uncorrected version of the same screen and on data that measures protein levels. Fourth, the gene sets that were used for the complex-level results can be replaced with curated sets. and tested with a formal lineage-aware enrichment analysis. Each of these extensions would move the shared dependency state that we describe here closer to a mechanistic claim.

### Practical implications

We make six recommendations. First, evaluate dependency signatures of genomic features on held-out lineages using a null that repeats the pipeline. Second, adjust for p53 status before interpreting any dependency associated with burden. Third, test whether weights follow the copy number of the genes themselves. Fourth, apply an unexpressed-gene negative control and report the expression-independence index with the held-out correlation, using genes matched on copy-number features and dependency variance as the comparison, and report held-out r by expression bin to show where the expression-independent component ends. Fifth, report per-lineage sign counts together with pooled r, because the pooled value hid five lineages in which the residual signature did not transfer. Sixth, report how much of a signature is removed by WGD, ploidy, aneuploidy and p53 status, against matched random gene sets.

## CONCLUSIONS

Held-out validation against a full-procedure null shows that a dependency signature is shared across lineages, but it does not show that the signature reflects gene function. A negative control of never-expressed genes addresses that question. Applied to copy-number burden, the control shows that the signature is dominated by an expressed p53-status axis that replicates in RNA interference, that a smaller gain-associated part is present in expressed genes and absent from unexpressed genes, and that between about a third and nearly three quarters of the burden signature (0.30 to 0.73, depending on the ratio and on matching for dependency variance), and most of the conserved dependency of a gene on its own copy number, does not depend on expression and cannot reflect gene function. Most of the unexpressed-gene signal, and more than half of the matched-gene signal, is shared with line-level genome state in both CRISPR and RNAi, and published WGD and aneuploidy gene lists share more of their association with this axis than matched random genes do. Scoring with expressed genes only improves transfer. Reporting signatures with the unexpressed-gene control, the expression-independence index, held-out r by expression bin and a genome-state decomposition would make claims about gene function comparable between studies.

## DATA AVAILABILITY

All data are publicly available from the CancerDependencyMap (DepMap) portal at https://depmap.org/portal/download/all/ (release DepMap Public 26Q3). The data include the CRISPRGeneEffect.csv file, the OmicsCNGeneWGS.csv file, the Model.csv file, the log2(TPM+1) expression matrix and the somatic mutation matrices for damaging mutations and hotspot mutations from the release. Also included are the DEMETER2 combined gene-dependency scores. Published gene lists come from references [30] (Cohen-Sharir, Y. et al. Aneuploidy renders cancer cells vulnerable to mitotic checkpoint inhibition. Nature 590, 486–491 (2021)). [35] (Quinton, R. J. et al. Whole-genome doubling confers unique genetic vulnerabilities on tumour cells. Nature 590, 492–497 (2021)). Per-lineage statistics and null summaries that support every figure and table are provided in the text.

## ETHICS STATEMENT

This study analysed only publicly available data from established human cancer cell lines. It involved no new experiments with human participants, human tissue or animals, and used no identifiable personal data. No ethical approval was therefore sought.

## AUTHOR CONTRIBUTIONS

Annewsh Dikshit conceived the study, performed the data analysis and computational work, and wrote the original draft of the manuscript.

Arpita Dikshit provided biological understanding and interpretation of the findings, supervised the work, and reviewed and edited the manuscript. Both authors reviewed and approved the final manuscript.

## ACKNOWLEDGEMENTS

The authors thank the Cancer Dependency Map (DepMap) project and the Broad Institute for generating and openly releasing the CRISPR, RNA interference, copy-number, expression and mutation data on which this study is based, and the developers of the Chronos and DEMETER2 models. We are also grateful to the authors of the published whole-genome doubling and aneuploidy studies whose gene lists were reanalysed here, to the developers of the open-source software used for the analyses, and to colleagues and family for their encouragement and informal feedback during the preparation of this manuscript.

